# Fine-tuning of tubulin acetylation and lactylation mediated by *α*TAT1 affects ciliary length and dynamics in *Chlamydomonas*

**DOI:** 10.64898/2026.12.17.774995

**Authors:** Tomohiro Kubo, Toshiyuki Oda

## Abstract

α- and β-tubulin undergo several post-translational modifications (PTMs) that regulate the stability and functions of the microtubule cytoskeleton. Recently, lactylation of α-tubulin at lysine 40 (K40) was identified in hippocampal neurons, where it promotes microtubule polymerization (Sun et al., 2024). However, the presence and role of this modification in other microtubule-based structures remain unknown. Here, using the unicellular alga *Chlamydomonas*, we demonstrate that axonemal α-tubulin undergoes lactylation in both the outer-doublet and central-pair microtubules, and that αTAT1 controls both tubulin acetylation and lactylation. Mutant analysis revealed that loss of HDAC6 had little effect on axonemal lactylation, whereas loss of SIRT2 caused a modest increase, suggesting that SIRT2 functions as a delactylase for axonemal microtubules. Furthermore, both tubulin acetylation and lactylation critically affect ciliary length and maintenance; mutations that elevate either modification (*hdac6-1* and *sirt2-1*) lead to shortened steady-state cilia and impaired regeneration, phenotypes that are fully rescued by introducing the *atat1-1* mutation. These results establish that a finely tuned quantitative balance between tubulin acetylation and lactylation, orchestrated by αTAT1, HDAC6, and SIRT2, governs proper ciliary length integrity.

**Summary statement:** Tubulin lactylation was found to occur in *Chlamydomonas* cilia most likely catalyzed by α-tubulin acetyltransferase. Proper balance of acetylation and lactylation is critical for axonemal integrity.

## Introduction

α- and β-tubulin undergo post-translational modifications (PTMs), including acetylation, tyrosination, polyglutamylation, polyglycylation, methylation, and phosphorylation. These PTMs modulate microtubule dynamics and influence intracellular transport, signal transduction, and cell polarity (Janke and Kneussel, 2010; Song and Brady, 2015). Dysregulation of tubulin PTMs has been implicated in various human diseases including neurodegenerative disorders and cancer (Janke, 2014). Investigating tubulin PTM regulation is therefore critical for future therapeutic strategies.

Lactylation was originally reported as a histone modification that promotes gene transcription (Zhang et al., 2019). Because this modification uses a metabolic byproduct, lactate, it established a direct link between cellular metabolic state and gene regulation (Zhang et al., 2019). Subsequently, lactylation of α-tubulin at lysine 40 (K40) was identified in the microtubules of hippocampal neurons (Sun et al., 2024). Given that K40 is also a target for acetylation (L’Hernault and Rosenbaum, 1985; LeDizet and Piperno, 1987), this overlap suggests a potential competition between the two modifications. Furthermore, while lactylation enhances microtubule dynamicity (Sun et al., 2024), acetylation is known to provide resistance against physical breakage (Maruta et al., 1986; LeDizet and Piperno, 1986; Piperno et al., 1987; Portran et al., 2017; Xu et al., 2017). The contrasting roles of these modifications suggest that cells fine-tune microtubule properties by balancing them. Determining whether lactylation and acetylation regulate microtubule dynamicity in non-neuronal cells is therefore essential for understanding the broader significance of these two modifications.

The enzymes involved in the regulation of tubulin lactylation in mammalian neurons were identified as the tubulin deacetylases, histone deacetylase 6 (HDAC6) and sirtuin 2 (SIRT2) (Sun et al., 2024). HDAC6, a well-known deacetylase (Hubbert et al., 2002; Zhang et al., 2003), has been shown to regulate intracellular transport (Valenzuela-Fernández et al., 2008), the clearance of misfolded proteins (Kawaguchi et al., 2003), and autophagy (Iwata et al., 2005). Unexpectedly, in neuronal cells, HDAC6 was also shown to catalyze tubulin lactylation by acting as a lactyltransferase (Sun et al., 2024). SIRT2, a member of the sirtuin family of NAD^+^-dependent deacetylases, has similarly been implicated in the regulation of microtubule dynamics through α-tubulin deacetylation (North et al., 2003; Dryden et al., 2003). In contrast to HDAC6, SIRT2 was found to act as a delactylase (Sun et al., 2024). Furthermore, the α-tubulin acetyltransferase (αTAT1) MEC-17 (Akella et al., 2010; Shida et al., 2010; Kalebic et al., 2013; Kim et al., 2013) was also found to catalyze α-tubulin lactylation, although its activity appears to be limited in mammalian cultured cells (Sun et al., 2024). The interplay between HDAC6, SIRT2, and αTAT1 suggests a finely tuned balance of tubulin acetylation and lactylation, which may be critical for maintaining microtubule functionality under diverse cellular conditions. However, it remains unclear which types of microtubules, other than those in neurons, undergo lactylation, and how this modification affects the dynamics of such microtubule structures.

Here, we investigated tubulin lactylation in the biflagellated unicellular alga *Chlamydomonas reinhardtii*, a well-established model for studying microtubule-based structures such as cilia, transition zones, basal bodies, and cytoplasmic microtubules (Silflow and Lefebvre, 2001). We found that ciliary α-tubulin undergoes lactylation and demonstrated that αTAT1 is the major determinant of α-tubulin lactylation as well as acetylation in this organism. Our results reveal an evolutionary divergence in the enzymatic machinery that writes the tubulin code, where αTAT1 plays a far more prominent role in lactylation in cilia than in the mammalian cytoplasm. These findings establish *Chlamydomonas* as a valuable complementary system for exploring the physiological significance of tubulin lactylation beyond the neuronal context.

## Results

### Axonemal tubulin undergoes lactylation in *Chlamydomonas*

To determine whether protein lactylation occurs in *Chlamydomonas*, we performed indirect immunofluorescence microscopy (IFM) on nuclear-flagellar apparatuses (NFAps) using the anti-L-lactylated lysine (anti-Lac K) antibody (Figure 1A). Strikingly, strong labeling of the axoneme was observed (Figure 1B). The rootlet microtubules, a cortical microtubule bundle extending from the basal body into the cytoplasm, were also stained, albeit weakly. In contrast, no signal was detected in the sample without the primary antibody (Figure 1B). These results provide the first evidence for the presence of lactylated proteins in these organelles. The signal intensity in the axoneme exhibited a characteristic distribution, being generally lower in the proximal region and increasing toward the distal tip (Figure 1B).

**Figure 1.**
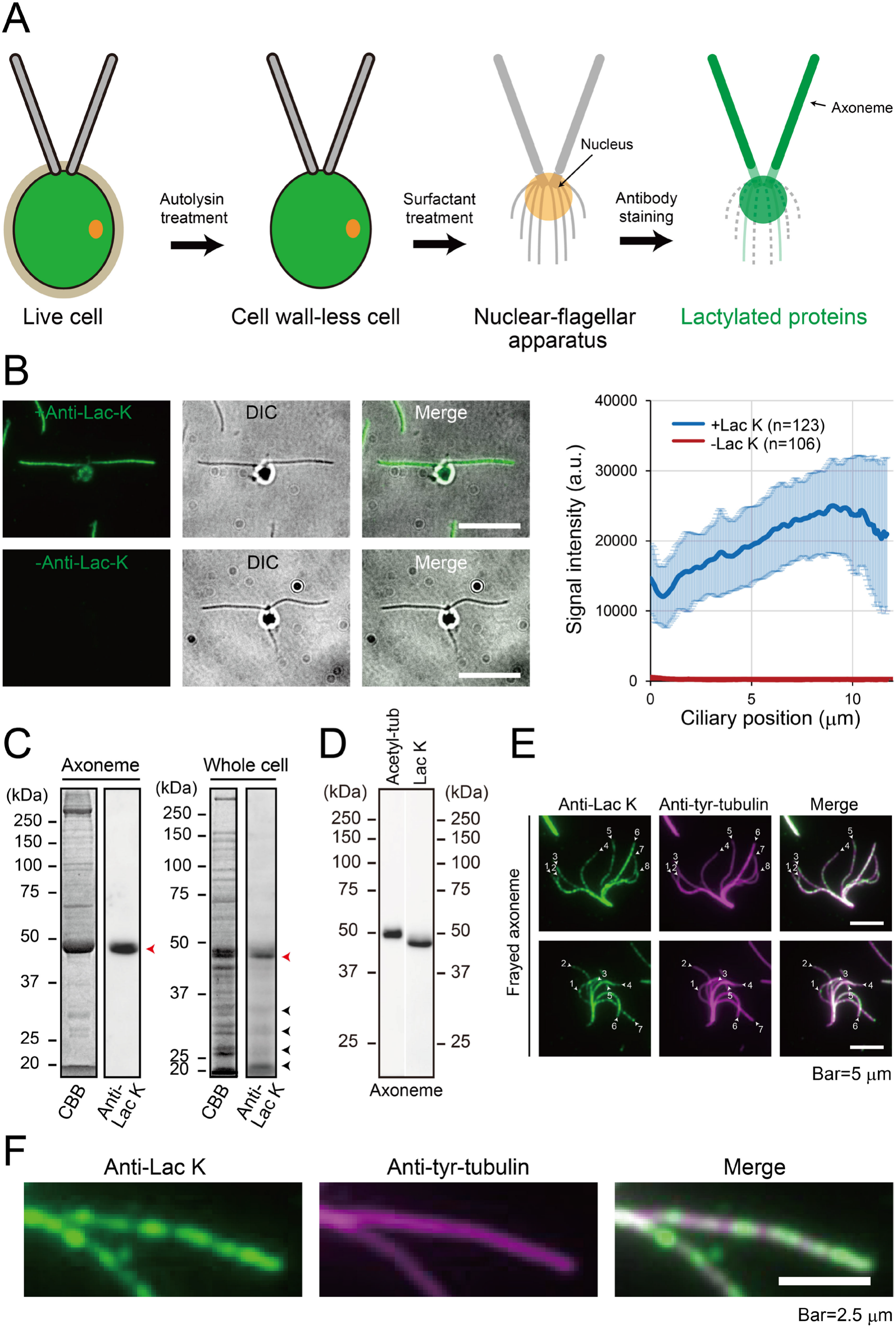
The antibody recognizing lactylated lysine strongly stains the axoneme. (A) Diagram illustrating the preparation of the nuclear-flagellar apparatus (NFAp). (B) The NFAps were stained with anti-L-lactylated lysine (anti-Lac K) antibody. Average signal intensities along the axonemes are shown (right). (C) CBB-stained gels and Western blot analyses with anti-Lac K antibody using axonemal and whole-cell fractions. Tubulin bands were indicated by red arrowheads, while other potentially lactylated proteins are indicated by black arrowheads. (D) Strict comparison of the electrophoretic mobility between acetylated and lactylated products. Axonemal sample was run on the same gel and transferred to a single membrane, and the images were strictly aligned at the exact vertical position to compare the electrophoretic mobility of the bands. (E) Disintegrated axonemes double stained by anti-Lac K and anti-tyrosinated tubulin antibodies. Same numbers of bundles were stained by the two antibodies, suggesting that all axonemal microtubules, including the central-pair microtubules, are lactylated. (F) Enlarged example of a single axonemal microtubule stained by anti-Lac K and anti-tyrosinated tubulin antibodies.

Western blotting of the axoneme using anti-Lac K showed a strong band at approximately 50 kDa, most likely corresponding to tubulin (Figure 1C, left). In whole-cell lysates, a putative tubulin band at approximately 50 kDa was also observed, along with several weaker signals, including three bands between 25-37 kDa and a single band around 20 kDa (Figure 1C, right). These results suggest that tubulin is the major lactylated protein in both the axoneme and cytoplasm. Importantly, this band migrated at a slightly lower position than acetylated α-tubulin (Figure 1D). In addition to the manufacturer’s validation showing no cross-reactivity with other lysine acylations (including acetylation), this distinct electrophoretic mobility indicates that the ∼50 kDa band does not simply result from cross-reactivity of the anti-Lac K antibody with the abundant acetylated α-tubulin in the axoneme.

Next, we examined the presence of lactylation in disintegrated axonemes. Isolated axonemes were treated with ATP and protease to induce microtubule separation followed by immunostaining with anti-Lac K and anti-tyrosinated tubulin antibodies. Since both the outer doublet and central pair microtubules undergo tubulin tyrosination (Johnson, 1998), the anti-tyrosinated tubulin antibody was used as a marker for staining all axonemal microtubules. Immunostaining of the disintegrated axonemes revealed that essentially all microtubule bundles were stained with the anti-Lac K antibody (Figure 1E), indicating that tubulins in both outer doublets and the central-pair microtubules are lactylated. This is in contrast with tubulin polyglutamylation and glycylation, which occur exclusively in the outer-doublet microtubules but not in the central pair microtubules (Kubo et al., 2010; 2024). Furthermore, we observed that the anti-Lac K staining along individual axonemal microtubules appeared slightly punctate rather than uniform (Figure 1F), suggesting a sparser distribution of lactylation compared to other dense tubulin modifications such as acetylation and tyrosination. In summary, axonemal tubulin most likely undergoes lactylation in *Chlamydomonas*.

### Lactylation occurs at *α*-tubulin lysine 40 (K40)

Because tubulin lactylation occurs at α-tubulin K40 in hippocampal neurons (Sun et al., 2024), we next examined whether the same residue is lactylated also in *Chlamydomonas*. To this end, we introduced the K40Q substitution into TUA1 in the *tua2* mutant background, which is deficient in the *TUA2* gene (Figure 2A, 2B). Because *TUA1* and *TUA2* encode identical coding sequences, this approach allows isolation of strains expressing a single α-tubulin species (Kubo et al., 2023). By co-introducing single-stranded DNA encoding the K40Q along with a selection marker into the *tua2* mutant, we obtained a strain expressing K40Q-mutant TUA1. This strain was designated *TUA1(K40Q) tua2* (hereafter *K40Q*, Supplemental Table 1). Western blotting of whole-cell and axonemal fractions showed that α-tubulin acetylation was completely lost in the *K40Q* mutant (Figure 2C, left). Western blot of the axoneme further revealed a complete loss of lactylated tubulin (Figure 2C, right), indicating that K40 residue is essential for this modification. Although the lactylated tubulin band migrated slightly faster than acetylated α-tubulin (Figure 1D), this complete loss of signal in the *K40Q* mutant rules out the possibility that the band is derived from β-tubulin. IFM demonstrated the loss of both acetylation and lactylation signals in the K40Q mutant (Figure 2D, 2E), further confirming the significance of K40 residue for both modifications.

**Figure 2.**
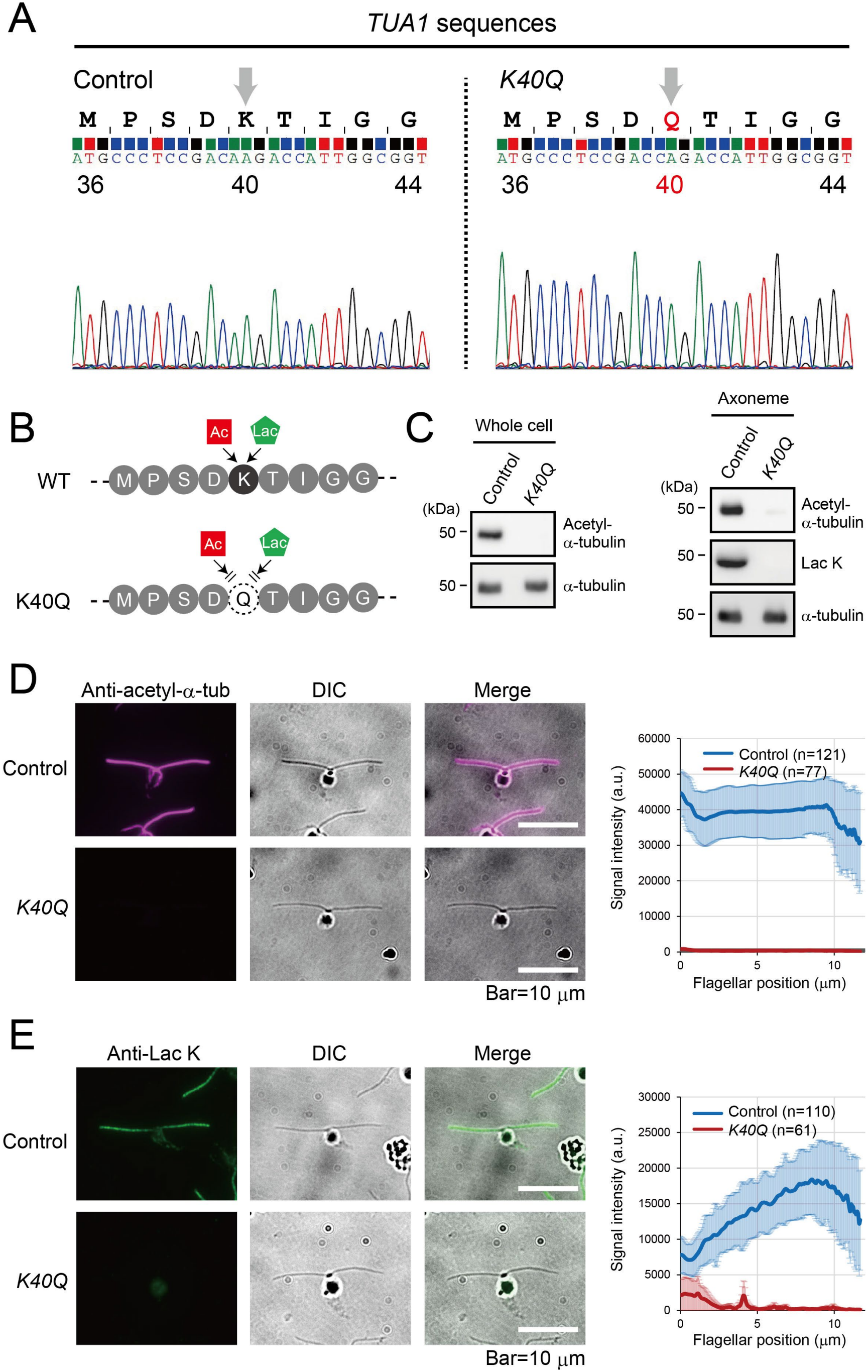
Axonemal α-tubulin undergoes lactylation at K40. (A) Generation of the *TUA1(K40Q) tua2* mutant (hereafter *K40Q*). Sequencing determined that K40 of α-tubulin is replaced by glutamine (Q) residue. (B) Comparison of α-tubulin sequences around K40 in Control (*tua2*) and *K40Q* mutant. (C) Western blot of whole-cell (left panel) and axonemal (right panel) fractions from *tua2* and *K40Q* mutants probed with the indicated antibodies. (D, E) Immunofluorescence microscopy of *tua2* and *K40Q* NFAps stained by anti-acetylated tubulin (D) or anti-Lac K (E) antibodies. Signal intensities were measured from axonemal bases, and the average values were obtained.

### The *atat1-1* mutant completely lacks tubulin lactylation

To identify factors required for tubulin lactylation in *Chlamydomonas*, we investigated several strains including the recently characterized *atat1-1* mutant that completely lacks tubulin acetylation (Kubo et al., 2026). Surprisingly, we found that the anti-Lac K staining of the axonemal microtubule is completely absent in the *atat1-1* NFAps (Figure 3A). Western blot analyses of axonemal and whole-cell samples also demonstrated that *atat1-1* completely lacks α-tubulin lactylation (Figure 3B). These findings indicate that αTAT1 is involved in both acetylation and lactylation of α-tubulin K40.

**Figure 3.**
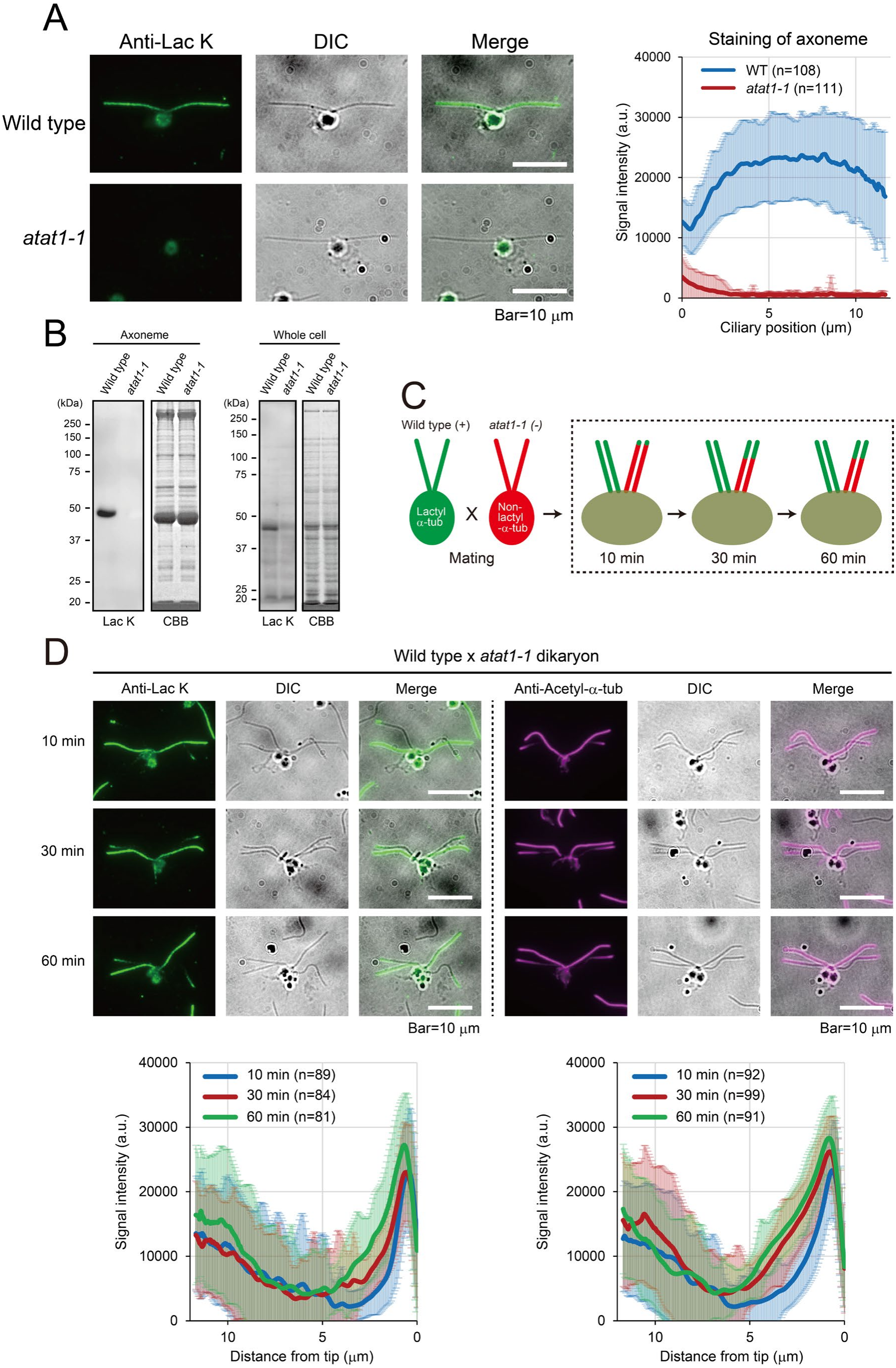
Tubulin lactylation is abolished in the *atat1-1* mutant. (A) Immunofluorescence microscopy of the wild-type (cc124) and *atat1-1* cells stained with the anti-Lac K antibody (left panels). Fluorescence intensity profiles along the axonemes are shown in the right panel. (B) Western blotting and CBB-stained gels of axonemal and whole-cell samples prepared from wild-type (cc124) and *atat1-1* cells. (C) Schematic illustration of the dikaryon rescue assay for tubulin lactylation. (D) Immunofluorescence microscopy of dikaryons generated by mating wild-type (cc125) and *atat1-1* gametes. Dikaryons were stained with anti-Lac K antibody (left panels) or anti-acetylated tubulin antibody (right panels). Fluorescence intensities were measured from the distal tips of the axonemes and averaged.

We recently showed that tubulin acetylation can be recovered from the ciliary tip in stable, acetylation-deficient cilia by observing dikaryon cells formed between wild-type and *atat1-1* cells (Kubo et al., 2026). To investigate whether tubulin lactylation behaves similarly, lactylation recovery in the same dikaryon system was investigated. Tubulin lactylation was restored from ciliary tips in the lactylation-deficient cilia at 10, 30, and 60 min after cell fusion, mirroring the pattern observed for acetylation recovery (Figure 3C, 3D). Over time, the signal intensity of both lactylation and acetylation increased and gradually extended toward the base. These findings suggest that αTAT1 is required for both tubulin acetylation and lactylation at ciliary tips. The tip-directed recovery pattern is consistent with our separate observation that αTAT1 localizes to the ciliary tip (Kubo et al., 2026), supporting its role in promoting tubulin lactylation at this site.

### Intraflagellar transport (IFT) regulates ciliary tubulin lactylation

Because intraflagellar transport (IFT) mediates the ciliary transport of αTAT1 (Kubo et al., 2026), we hypothesized that shifting *fla10-1* cells, which carry a temperature-sensitive mutation in the anterograde IFT kinesin FLA10 (Walther et al., 1994; Kozminski et al., 1995), to the restrictive temperature would reduce ciliary tubulin acetylation and lactylation. Wild-type and *fla10-1* cells were incubated at either 25℃ or 33℃ for 60 min, and their NFAps were stained with anti-Lac K or anti-acetylated α-tubulin antibodies. In wild-type cells, incubation at the restrictive temperature slightly decreased the lactylation signal intensity (Figure 4A), whereas the acetylation signal intensity remained essentially unchanged or was slightly increased (Figure 4B). By contrast, in *fla10-1* cells, incubation at 33℃ markedly increased the lactylation signal intensity to approximately twice that observed at 25℃ (Figure 4A), whereas the acetylation signal intensity increased only modestly (Figure 4B). Thus, lactylation and acetylation did not change in parallel following FLA10 inactivation. This result was unexpected because the ciliary abundance of αTAT1 in the *fla10-1* mutant decreases under the same conditions (Kubo et al., 2026). Thus, the accumulation of ciliary tubulin lactylation cannot be explained simply by changes in the amount of ciliary αTAT1. Instead, disruption of IFT may alter the turnover of lactylated tubulin within cilia.

**Figure 4.**
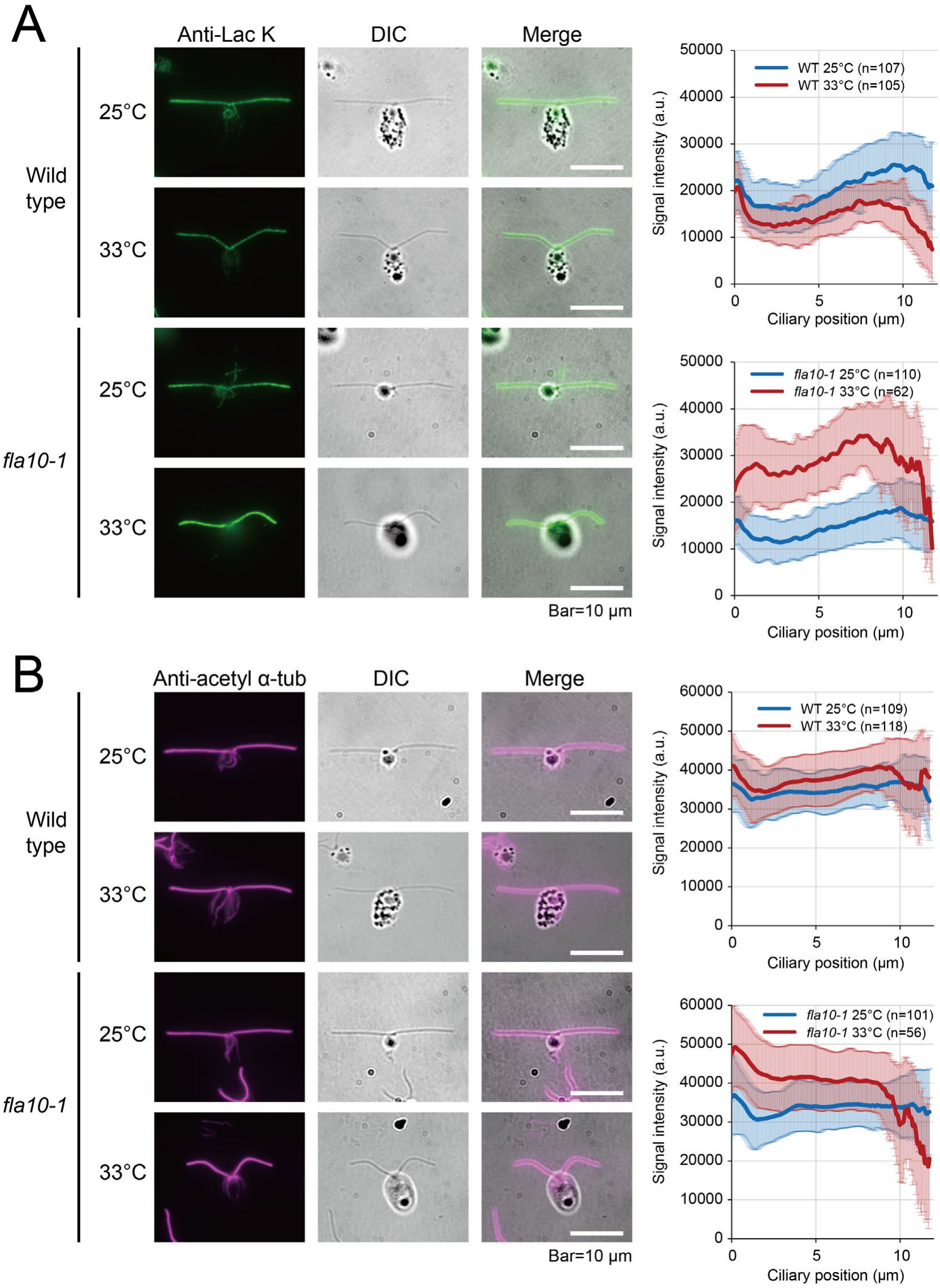
Lactylation and acetylation increase upon inhibition of IFT. NFAps were isolated from wild-type and *fla10-1* cells and stained with either (A) an anti-Lac K antibody or (B) an anti-acetylated α-tubulin antibody for immunofluorescence microscopy. Prior to NFAp isolation, cells were incubated at either 25℃ or 33℃.

### Loss of SIRT2 leads to a modest increase in axonemal tubulin lactylation

A recent study demonstrated that mammalian HDAC6 acts as a primary lactyltransferase catalyzing α-tubulin lactylation (Sun et al., 2024), whereas SIRT2 functions as a robust delactylase. To investigate whether these counteracting enzymatic activities on tubulin lactylation are conserved in the ciliary axoneme, we generated novel mutants, *hdac6-1* and *sirt2-1*, by targeted gene disruption using CRISPR/Cas9-mediated insertion of an antibiotic resistance cassette (Figure 5A; Picariello et al., 2020). PCR screening followed by genomic sequencing of the genomic flanking regions confirmed the insertion sites in *hdac6-1* and *sirt2-1* (Figure 5A). Reverse transcription quantitative PCR (RT-qPCR) further demonstrated that intact HDAC6 and SIRT2 transcripts were reduced by >97% compared with the wild-type strain cc124 (Supplemental Table 2, 3). We performed immunofluorescence microscopy of NFAps to examine tubulin lactylation levels in these mutants. Staining with an anti-Lac K antibody was essentially normal in the *hdac6-1* axoneme, whereas it was moderately increased in the *sirt2-1* axoneme compared with the wild-type control (Figure 5B). Consistent with this observation, Western blot analysis of isolated axonemes confirmed elevated lactylation levels in *sirt2-1* (Figure 5C). Both mutants exhibited normal swimming velocities (Figure 5D) and trajectories (Figure 5E), suggesting that the lack of these genes has little effect on axonemal motility.

**Figure 5.**
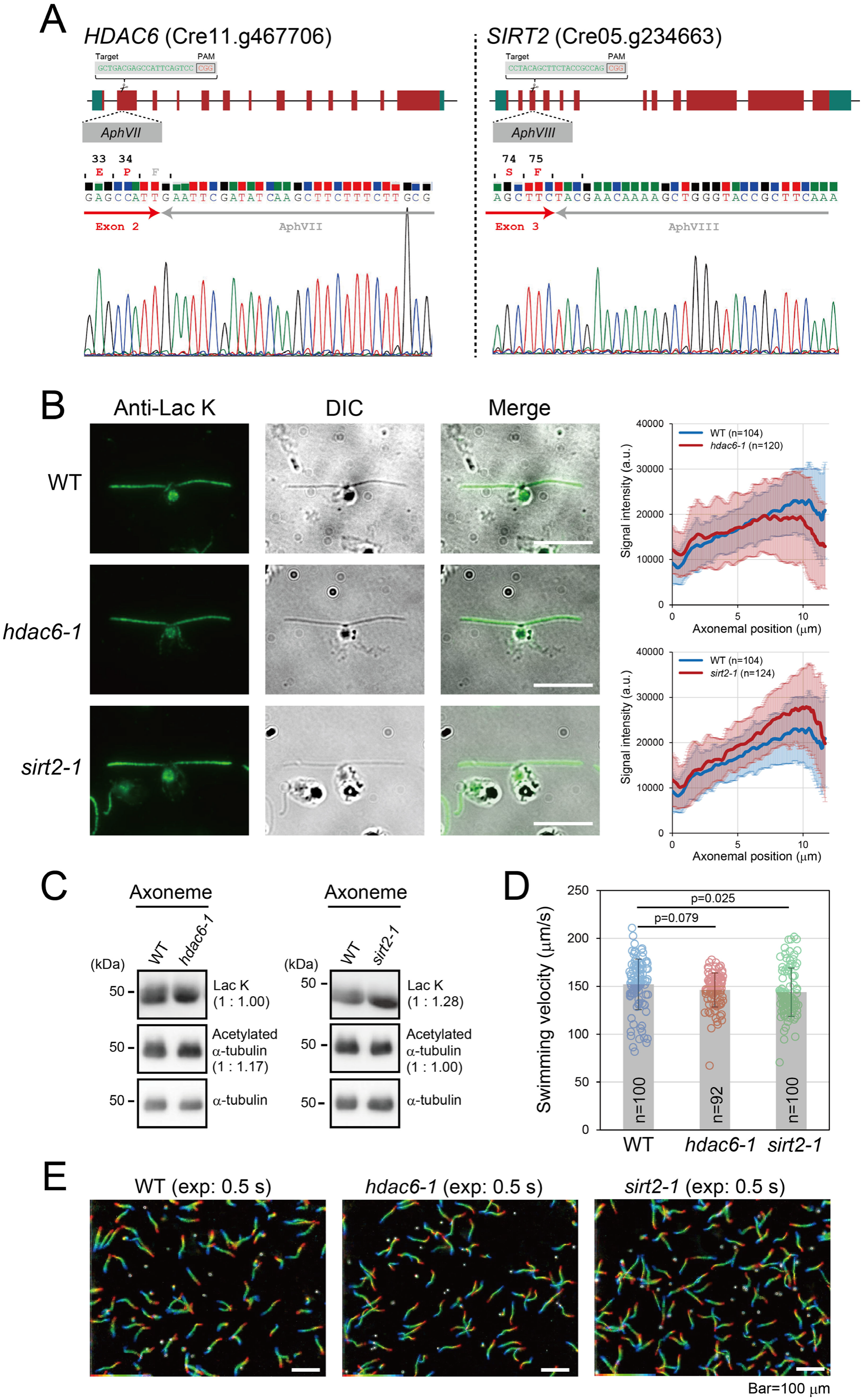
SIRT2 deficiency mildly increases the level of axonemal tubulin lactylation. (A) Gene structures of *HDAC6* (Cre11.g467706) and *SIRT2* (Cre05.g234663). Exons and untranslated regions are shown in dark red and greenish blue, respectively. Hygromycin- or paromomycin-resistance cassettes (dark gray) were integrated into the indicated exons of the respective genes. (B) Immunofluorescence microscopy of the wild-type (cc124), *hdac6-1*, and *sirt2-1* cells stained with the anti-Lac K antibody (left panels). Fluorescence intensity profiles along the axonemes are shown in the right panel. (C) Western blotting of axonemal samples prepared from wild-type (cc124), *hdac6-1*, and *sirt2-1* cells. Relative band intensities normalized to α-tubulin are indicated. (D) Swimming velocities and (E) trajectories of wild-type (cc124), *hdac6-1*, and *sirt2-1* cells.

Given that HDAC6 and SIRT2 have been widely characterized as tubulin deacetylases (Hubbert et al., 2002; North et al., 2003), we investigated whether the *hdac6-1* and *sirt2-1* mutants display hyperacetylated tubulin. Western blot analysis of isolated axonemes showed normal or only slightly increased levels of tubulin acetylation in both strains (Figure 5C). Consistent with this, immunofluorescence microscopy of NFAps revealed essentially normal levels of axonemal tubulin acetylation in both strains (Figure 6A, 6B). However, we found a defect in the acetylation of cortical microtubules in *hdac6-1*. In wild-type *Chlamydomonas*, tubulin acetylation within the cell body is typically restricted to the four cruciate rootlet microtubule bundles (LeDizet and Piperno, 1986). Intriguingly, both the length and number of these acetylated rootlet microtubules were significantly increased in *hdac6-1*, whereas acetylation of rootlet microtubules in *sirt2-1* was normal (Figure 6A, 6C).

**Figure 6.**
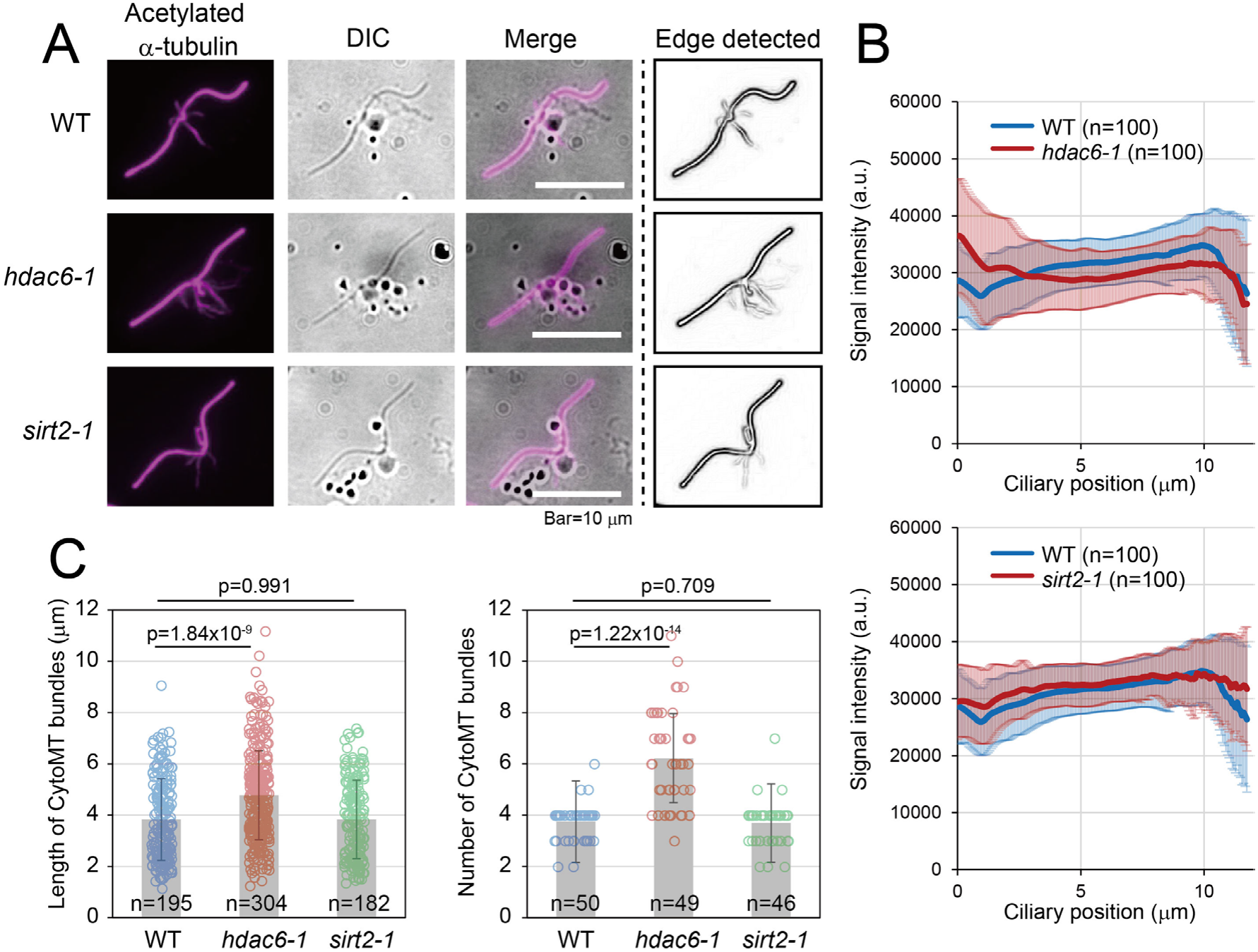
Loss of HDAC6 increases the abundance of acetylated cortical microtubules. (A) Immunofluorescence microscopy of wild-type (cc124), *hdac6-1*, and *sirt2-1* NFAps stained with an anti-acetylated α-tubulin antibody. Edge-detected images are shown to clearly visualize individual cortical microtubules. (B) Fluorescence intensity profiles of acetylated tubulin along the axonemes. (C) Quantification of the length and number of cortical-microtubule bundles stained with the anti-acetylated α-tubulin antibody.

As the anti-Lac K antibody stains cortical microtubules albeit weakly, we compared the length and number of lactylated cortical microtubules among these strains. The wild-type and *hdac6-1* strains typically showed approximately two stained cortical microtubule bundles with an average length of 5 μm (Figure 7A, 7B). However, the *sirt2-1* strain exhibited a slight but significant increase in the length and number of lactylated cortical microtubules (Figure 7A, 7B).

**Figure 7.**
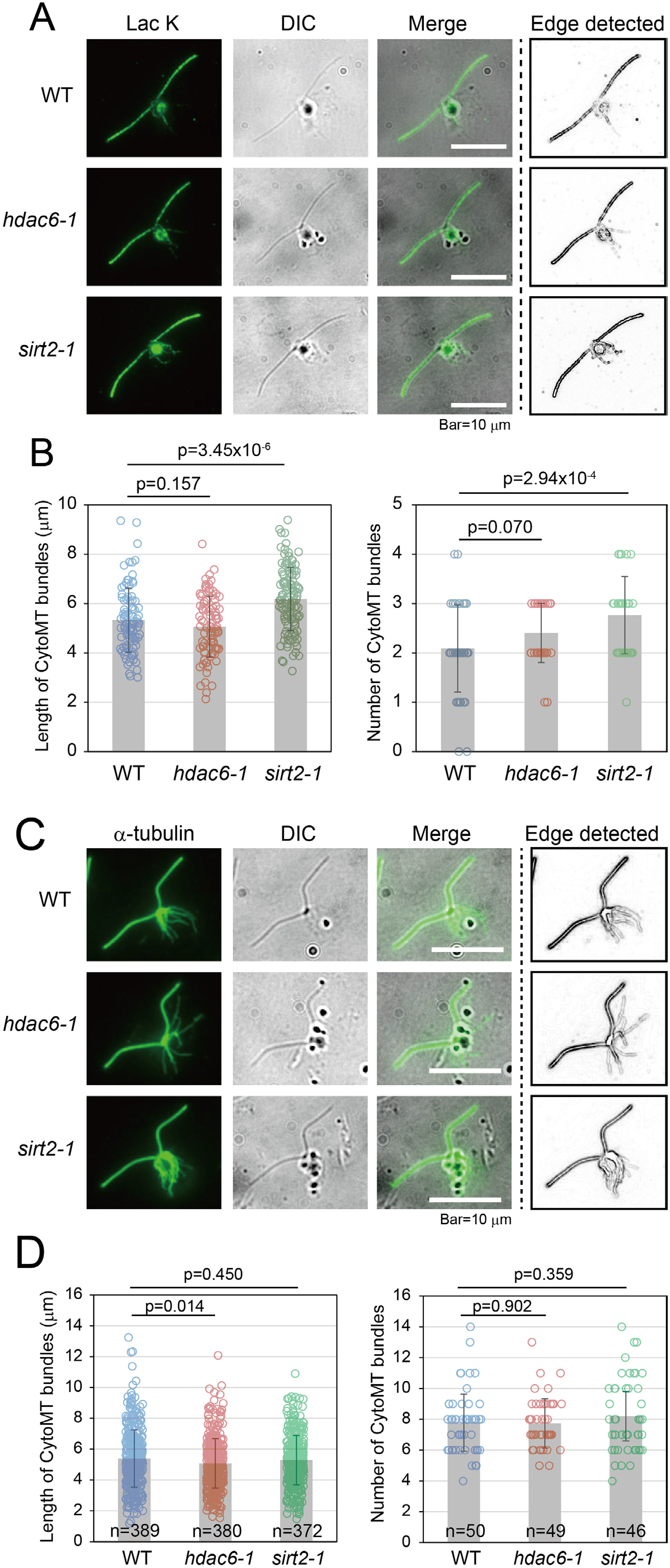
The *sirt2-1* mutant shows increased lactylated cortical microtubules. (A) Immunofluorescence microscopy of wild-type (cc124), *hdac6-1*, and *sirt2-1* NFAps stained with an anti-Lac K antibody. Edge-detected images are shown to clearly visualize individual cortical microtubules. (B) Quantification of the length (left) and number (right) of cortical-microtubule bundles stained with the antibody. (C) Immunofluorescence microscopy of wild-type (cc124), *hdac6-1*, and *sirt2-1* NFAps stained with an anti-α-tubulin antibody. Edge-detected images are shown to clearly visualize individual cortical microtubules. (D) Quantification of the length and number of cortical-microtubule bundles stained with the anti-α-tubulin antibody.

Finally, the overall abundance of cortical microtubules was investigated using an anti-α-tubulin antibody. Even though the levels of modified cortical microtubules were increased in both *hdac6-1* and *sirt2-1*, the overall abundance of cortical microtubules in these mutants remained almost unaffected (Figure 7C, 7D). In summary, these results demonstrate that HDAC6 functions primarily as a deacetylase for cortical microtubules, whereas SIRT2 likely acts as a delactylase that affects lactylation levels of cortical and axonemal microtubules rather than contributing to tubulin acetylation.

### Both tubulin acetylation and lactylation affect ciliary assembly

Finally, ciliary length and regeneration in the generated mutant strains were examined. Under steady-state conditions, the *hdac6-1* mutant exhibited significantly shorter cilia than the wild-type strain (Figure 8A). During ciliary regeneration following deciliation, *hdac6-1* cilia initially elongated at a rate comparable to that of wild-type cilia (up to ∼45 min) but plateaued prematurely at a shorter final length both in the presence and absence of cycloheximide, a protein-synthesis inhibitor (Figure 8B). Similarly, the *sirt2-1* mutant displayed slightly shorter steady-state cilia (Figure 8A) and, despite normal initial elongation kinetics, reached a shorter regenerated length regardless of cycloheximide treatment (Figure 8C). These results indicate that hyperacetylation and hyperlactylation of tubulin do not impair the initial rate of ciliary assembly but instead restrict the final achievable ciliary length.

**Figure 8.**
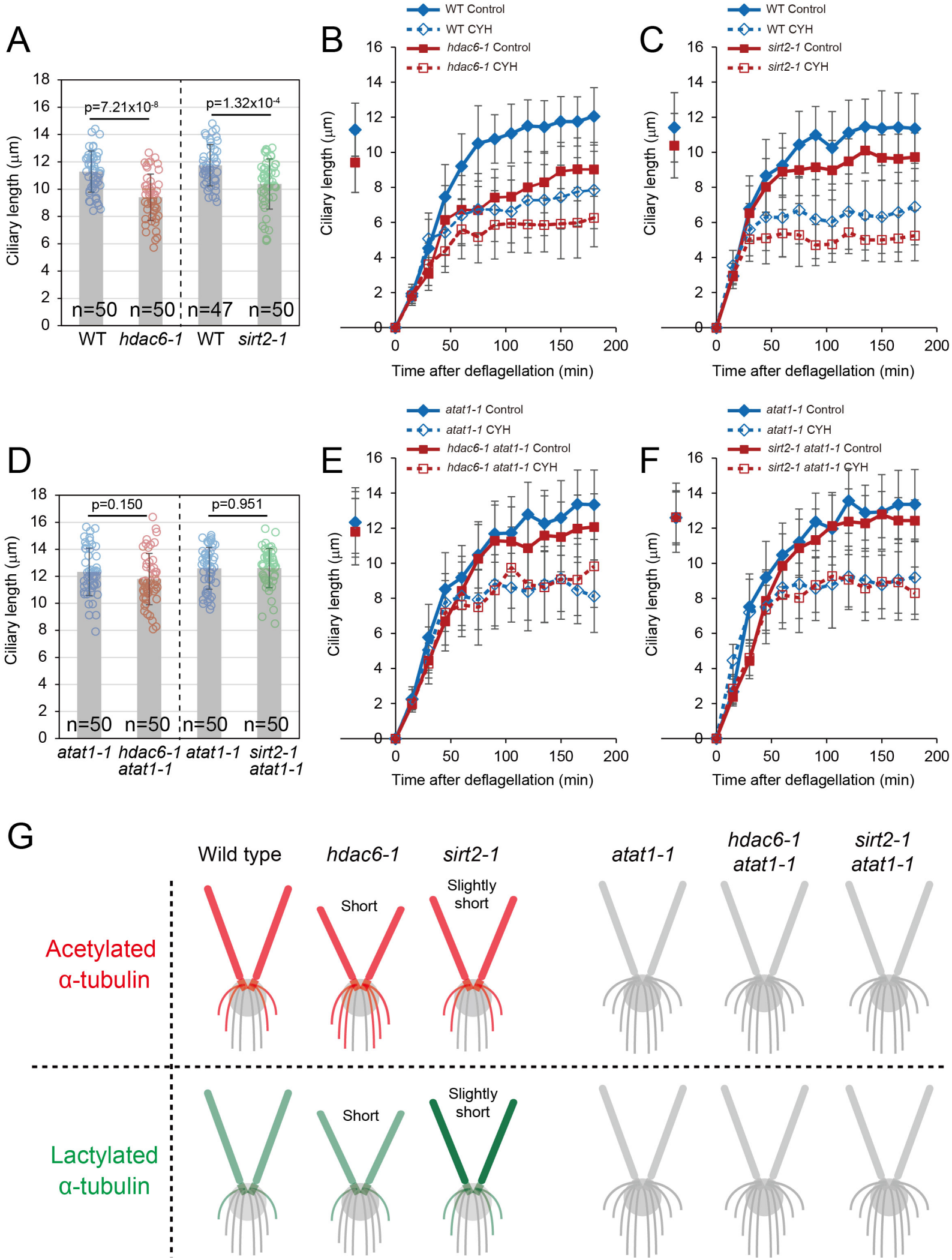
Both tubulin acetylation and lactylation affect ciliary length. (A) Steady-state ciliary lengths of wild-type, *hdac6-1*, and *sirt2-1* cells. (B) Ciliary regeneration kinetics of wild type and *hdac6-1* (±cycloheximide). (C) Ciliary regeneration kinetics of wild type and *sirt2-1* (±cycloheximide). (D) Steady-state ciliary lengths of *atat1-1*, *hdac6-1atat1-1*, and *sirt2-1atat1-1* cells. (E) Ciliary length and regeneration kinetics of *atat1-1* and *hdac6-1atat1-1* (±cycloheximide). (F) Ciliary length and regeneration kinetics of *atat1-1* and *sirt2-1atat1-1* (±cycloheximide). (G) Schematic representation showing the relationship between ciliary length and tubulin modification patterns observed by immunofluorescence.

Because the *atat1-1* mutant completely lacks both tubulin modifications, we next asked whether the defect in ciliary length observed in *hdac6-1* and *sirt2-1* could be rescued by the *atat1-1* mutation. Intriguingly, both *hdac6-1atat1-1* and *sirt2-1atat1-1* double mutants showed essentially indistinguishable phenotypes from those of *atat1-1* single mutant, namely, normal ciliary length and regeneration under standard conditions (Figure 8D) and prolonged regeneration in the presence of cycloheximide (Figure 8E, 8F; Kubo et al., 2026).

## Discussion

### *α*TAT1 may be a bifunctional transferase in *Chlamydomonas*

While HDAC6 has been reported to act as a principal lactyltransferase in mammalian neurons (Sun et al., 2024), our findings strongly indicate that αTAT1 functions as a bifunctional transferase mediating both tubulin acetylation and lactylation in *Chlamydomonas*. Given the complete lack of lactylation in *atat1-1* cilia (Figure 3A, 3B), αTAT1 is likely the sole major lactyltransferase functioning in cilia. Considering that most of axonemal α-tubulin is acetylated (Multigner et al., 1996), this predominance may reflect the local availability of acetyl-CoA versus lactyl-CoA, or the existence of regulatory factors that bias αTAT1 activity toward acetylation. Furthermore, although *Chlamydomonas* metabolism is predominantly D-lactate-dependent (Burgess et al., 2016), this organism also possesses a functional L-lactate oxidase (CrLOX) that specifically oxidizes L-lactate (Hackenberg et al., 2011), indicating the endogenous presence and turnover of L-lactate. Consistent with this, our results support the utilization of an L-lactate pool for tubulin lactylation in *Chlamydomonas*. Generating and analyzing *lox* mutants will therefore be an important future approach to determine the presence of an endogenous L-lactate pool and its contribution to tubulin lactylation. In addition, how a single enzyme transfers both acetyl and lactyl moieties onto K40 remains structurally unknown, and directly demonstrating in vitro lactyltransferase activity of Chlamydomonas αTAT1 as well as confirming K40 lactylation by mass spectrometry remain key challenges. Finally, whether the predominant lactyltransferase activity of αTAT1 over HDAC6 is specific to algae or conserved across eukaryotes awaits further investigation.

### Inhibition of IFT increases both tubulin acetylation and lactylation to different extents

Inactivation of IFT in the *fla10-1* mutant at the restrictive temperature led to an increase in both tubulin lactylation and acetylation within the axoneme. Notably, this extent differed substantially between two modifications; lactylation increased approximately 2-fold, whereas acetylation showed only a modest increase (Figure 4). These observations raise two mechanistic questions.

First, why do both modifications increase when IFT is inhibited? We previously demonstrated that incubating *fla10-1* cells at the restrictive temperature reduces the total amount of ciliary αTAT1 (Kubo et al., 2026). Two possibilities could explain this apparent inconsistency. One possibility is that the turnover rate of axonemal microtubules affects the net modification levels. Suppressing IFT inhibits the continuous incorporation and turnover of tubulin dimers at the ciliary tip (Craft et al., 2015). This may allow modifications to progressively accumulate on the stabilized, pre-existing microtubules. A second possibility involves impaired turnover of αTAT1. Although new αTAT1 molecules can no longer enter the cilium without IFT, pre-existing αTAT1 molecules may fail to exit cilia. The increased local concentration of αTAT1 on the axonemal lattice may facilitate modification levels.

Second, what alters the relative balance between lactylation and acetylation under the restrictive condition compared with the steady state? Importantly, wild-type cells shifted to 33℃ exhibited a slight decrease rather than an increase in ciliary lactylation (Figure 4A), ruling out the possibility that the ∼2-fold increase observed in *fla10-1* reflects a global elevation of cellular lactate caused by heat stress. Instead, this selective accumulation appears to be a phenomenon specific to the ciliary compartment upon IFT arrest. One possibility is that the enzymatic properties of αTAT1 become biased toward lactylation when IFT is inactivated. Alternatively, loss of IFT at the restrictive temperature may alter local intraciliary metabolism or cofactor transport, increasing the local ratio of lactyl-CoA to acetyl-CoA within the cilium and thereby favoring tubulin lactylation through mass action.

### Roles of HDAC6 and SIRT2 for tubulin modifications

While small amounts of HDAC6 are present in the *Chlamydomonas* flagellar proteome, loss of HDAC6 did not significantly alter axonemal acetylation (Figure 5C, 6A). This is likely because axonemal tubulin is mostly acetylated in wild type and undergoes little deacetylation. HDAC6-dependent deacetylation of axonemal tubulin may instead primarily occur in the cytoplasm after ciliary disassembly. Indeed, the length and number of acetylated cortical microtubules were significantly increased in *hdac6-1* (Figure 6A, 8G), indicating that HDAC6 is active in the cytoplasm. In wild-type cytoplasm, the four rootlet microtubule bundles are long-lived and heavily acetylated, whereas the remaining cytoplasmic microtubules are unacetylated (Ringo et al., 1967; LeDizet and Piperno, 1986). Apparently, the non-rootlet microtubules were also acetylated in *hdac6-1*. How these unacetylated microtubules are protected from HDAC6 in normal conditions remains an open question.

Despite the absence of SIRT2 from the flagellar proteome, *sirt2-1* exhibited an increase in axonemal lactylation, indicating that SIRT2 functions as a delactylase in *Chlamydomonas*. Two mechanisms can explain this ciliary delactylation. First, SIRT2 might act in a cell-cycle-dependent manner, being transiently transported into cilia exclusively during assembly. Second, SIRT2 may function entirely within the cytoplasm, where tubulin delactylated by SIRT2 is used for ciliary assembly. Consistent with this idea, the lactylation level of cortical microtubules was increased in the *sirt2-1* strain (Figure 7A, 7B), supporting a cytoplasmic role for SIRT2. Because the antibodies generated against SIRT2 and HDAC6 did not perform reliably in this study (data not shown), elucidating the precise localization and enzymatic dynamics of SIRT2 and HDAC6 will be essential in future studies.

### Balance of tubulin acetylation and lactylation governs ciliary length

Interestingly, both *hdac6-1* and *sirt2-1* mutants exhibited shorter steady-state cilia compared to wild-type cells (Figure 8A). During the early phase of ciliary regeneration, both mutants elongated with nearly normal kinetics. However, as the cilia approached their steady-state length, a marked deceleration in elongation was observed in both mutants (Figure 8B, 8C). Although *hdac6-1* and *sirt2-1* share this short ciliary phenotype, our findings suggest that they arise from different mechanisms; an excessive accumulation of acetylated tubulin in the cytoplasm for *hdac6-1* (Figure 6A, 8G) and an elevation of lactylated tubulin within the axoneme for *sirt2-1* (Figure 5B, 5C, 8G).

In *hdac6-1*, the most prominent phenotype was the abnormal acetylation of cortical microtubules accompanied with short cilia. Two non-mutually exclusive mechanisms may explain this phenotype. First, excessive acetylation may over-stabilize cortical microtubules, impairing their depolymerization and limiting the supply of free tubulin dimers required for late-phase ciliary elongation (Wang et al., 2013). Second, loss of HDAC6 likely increases the proportion of already-acetylated soluble tubulin dimers in the cytoplasm. Because axonemal tubulin is normally acetylated after assembly into the axonemal lattice by αTAT1, pre-acetylated tubulin dimers may be less efficiently recognized by the intraflagellar transport (IFT) machinery or less favorably incorporated into the growing axonemal tip. Either or both mechanisms would explain why *hdac6-1* exhibits a shorter steady-state ciliary length and a pronounced defect in ciliary regeneration, particularly in the presence of cycloheximide when cells rely exclusively on the pre-existing cytoplasmic tubulin pool.

Conversely, *sirt2-1* displayed elevated levels of tubulin lactylation not only within the axoneme (∼1.3-fold; Figure 5C) but also in cortical microtubules (Figure 7A, 7B). According to Sun et al. (2024), lactylation promotes microtubule dynamics by accelerating both polymerization and depolymerization. Within the cilium, an elevated rate of microtubule turnover at the ciliary tip would destabilize the normally stable axonemal structure. Based on the balance-point model of ciliary length control (Marshall and Rosenbaum, 2001; Marshall et al., 2005), such an increase in the disassembly and turnover rate would shift the equilibrium between assembly and disassembly, resulting in the slightly shorter steady-state cilia observed in *sirt2-1*. Although lactylated tubulin appears to be sub-stoichiometric compared with densely distributed acetylated tubulin, as suggested by its punctate localization along axonemal microtubules (Figure 1F), even sparse modifications can locally modulate microtubule lattice properties or tip dynamics sufficiently to influence overall ciliary length. In addition, increased lactylation of cortical microtubules may alter the dynamics or availability of the cytoplasmic tubulin pool during ciliary assembly and maintenance. Thus, both axonemal destabilization and altered cytoplasmic tubulin dynamics likely contribute to the ciliary length phenotype of *sirt2-1*, although these possibilities remain to be directly tested.

The *atat1-1* mutant, which completely lacks both tubulin acetylation and lactylation, maintains wild-type ciliary length and exhibits normal regeneration kinetics (Kubo et al., 2026; Figure 8D, 8E, 8F). It remains puzzling that the increased modifications in *hdac6-1* and *sirt2-1* versus the total loss of these modifications in *atat1-1* do not simply result in opposing phenotypes. Importantly, introducing the *atat1-1* mutation into either the *hdac6-1* or *sirt2-1* background completely abolished their short ciliary phenotypes (Figure 8D, 8E, 8F). This epistasis of *atat1-1* over both *hdac6-1* and *sirt2-1* raises two critical points. First, it genetically confirms that the ciliary length defects are not caused by CRISPR-Cas9 off-target effects or non-tubulin substrates, which would persist independently of αTAT1, but are specifically driven by αTAT1-mediated increased modification of tubulin. Second, an unbalance of acetylated and lactylated tubulins disrupts the microtubule dynamics required for proper ciliary assembly and length maintenance. Thus, proper ciliary length and regeneration are governed by a fine-tuned quantitative balance between acetylation and lactylation. However, a limitation of the present study is the current difficulty in obtaining mutant strains specifically deficient in either acetylation or lactylation alone, given that both modifications target the same K40 residue via the same enzyme. Consequently, further dissection of their individual contribution to ciliary dynamics remains an important challenge for future investigation.

## Materials and Methods

### Strains and cultures

The *Chlamydomonas reinhardtii* strains used in this study are listed in Supplemental Table 1. Wild-type strains (cc124 and cc125) and the *fla10-1* (CC-1919) mutant were obtained from the *Chlamydomonas* Resource Center (University of Minnesota, St. Paul, MN, USA). For long-term maintenance, the cells were cultured on Tris-acetate-phosphate (TAP; Gorman and Levine, 1965) agar plates at 15℃. For the experiments, the cells were proliferated and cultured in TAP liquid medium at 25℃ with a 12:12 hour light/dark cycle. The genome editing experiments to generate mutants were performed according to Kubo et al. (2023; 2026). To generate *K40Q* mutant, *tua2* cells were co-transformed with a Cas9 ribonucleoprotein complex, a single-stranded oligodeoxynucleotide donor encoding the K40Q substitution (5’- ACTGCCTGGA GCACGGCATC CAGCCCGATG GCCAGATGCC CTCCGAC<u>CAG</u> ACCATTGGCG GTGGCGACGA TGCCTTCAAC ACCTTCTTCT -3’), and a hygromycin B-resistance gene cassette (AphVII) for selection. The *hdac6-1* and *sirt2-1* mutants were generated by inserting a hygromycin-resistance cassette (AphVII) into exon 2 of HDAC6 and a paromomycin-resistance cassette (AphVIII) into exon 3 of SIRT2, respectively. To generate the *hdac6-1atat1-1* and *sirt2-1atat1-1* double mutants, the *ATAT1* gene was disrupted by CRISPR/Cas9-mediated insertion of a paromomycin-resistance cassette (AphVIII) into *hdac6-1* and a hygromycin-resistance cassette (AphVII) into *sirt2-1*, respectively, using the crRNA targeting *ATAT1* described previously (Kubo et al., 2026). The crRNAs are listed in Supplemental Table 4.

### Indirect immunofluorescence microscopy

Immunostaining of nuclear-flagellar apparatuses (NFAps) was performed following the protocol described by Sanders and Salisbury (1995), with modifications as detailed in Kubo et al. (2024). Briefly, fully grown cells were suspended in 6 ml of autolysin (Picariello et al., 2020) and gently agitated for 60 minutes to remove cell walls. After washing with NB buffer (6.7 mM Tris-HCl (pH 7.2), 3.7 mM EGTA, 10 mM MgCl_2_, and 0.25 mM KCl), the cells were diluted with NB buffer before being placed on an 8-well slide glass (8 mm well; Matsunami, Osaka, Japan) pretreated with polyethylenimine. The cells were demembranated using 1% Igepal CA-630 (Sigma, St. Louis, MO, USA) and fixed with 2% paraformaldehyde in NB buffer for 10 minutes. Subsequent acetone and methanol treatments were carried out at −20°C for 5 minutes each. The cells were then blocked with blocking buffer (1% BSA and 3% Fish Skin Gelatin in PBS), followed by incubation with primary antibodies (Supplemental Table 5) and secondary antibodies (goat anti-rabbit IgG Alexa 488, 1:200, Invitrogen, Carlsbad, CA, USA; goat anti-mouse IgG Alexa Fluor 594, 1:200, Invitrogen). After treatment with antifade mountant (SlowFade Diamond, Thermo Fisher Scientific, Waltham, MA, USA), the cells were encapsulated with a glass coverslip. The samples were observed using a microscope (BX53, Olympus, Tokyo, Japan) equipped with a 100× UPlan FL N Oil objective lens (Olympus). Images were captured with a CCD camera (ORCA-Flash4.0 sCMOS, Hamamatsu, Shizuoka, Japan).

To prepare dikaryons for immunofluorescence microscopy, cells of opposite mating types were first grown on TAP agar plates for 6-7 days. Gametogenesis was induced by resuspending the cells in liquid GAM medium with gentle agitation for 3 h (Sager and Granick, 1954). Following cell wall removal by a 1-h autolysin treatment, mt+ and mt- gametes were combined and allowed to mate for designated time intervals. The resulting dikaryon cells were then fixed and immunostained according to the procedure described above.

### Isolation of axoneme

Axonemes were isolated according to Witman et al. (1972) with some modifications. Briefly, fully grown cells were collected with centrifugation (3,000 rpm, 5 min) and treated with 1 mM dibucaine-HCl (FUJIFILM Wako Pure Chemical, Osaka, Japan) to amputate their cilia. Cilia were washed and collected by centrifugation (15,000 rpm, 20 min, 4℃). Isolated cilia were suspended into HMDEK buffer (30 mM HEPES, 5 mM MgSO_4_, 1 mM DTT, 0.1 mM EGTA, and 25 mM CH_3_COOK) and demembranated by 0.1% Igepal CA-630 (Sigma) to prepare axonemal samples.

To visualize disintegrated axonemes by immunofluorescence microscopy, isolated axonemes were placed on a glass slide and treated with 0.1 mM ATP (Sigma-Aldrich) and 0.5 μg/ml nagarse (bacterial proteinase Type XXIV; Sigma-Aldrich). Immunostaining of the splayed axonemes was performed as described above in the “Indirect immunofluorescence microscopy” section.

### Western blotting

Western blot analysis was conducted as described by Towbin et al. (1979). SDS-protein samples were electrophoretically separated using handmade SDS-polyacrylamide gels (7.5% or 9% polyacrylamide) and then transferred onto a PVDF membrane (Immobilon-P, pore size 0.45 μm; Merck-Millipore, Burlington, MA, USA). The membrane was probed with primary antibodies (Supplemental Table 5), followed by secondary antibodies: goat anti-mouse IgG (H+L) (Invitrogen, Cat#31430) or goat anti-rabbit IgG (H+L) (Invitrogen, Cat#31460). After Chemi-Lumi One Super treatment (Nacalai Tesque, #02230), the membrane was visualized using the Fusion Solo S system (Vilber Bio Imaging, Marne-la-Vallée, France).

### Reverse transcription quantitative PCR (RT-qPCR)

RT-qPCR was performed as previously described (Sasaki et al., 2026). Briefly, total RNA was extracted from wild-type, *hdac6-1*, and *sirt2-1* cells by Trizol LS (Molecular Research Center, Cincinnati, OH, USA), and cDNA was synthesized using ReverTraAce (TOYOBO, Osaka, Japan). RT-qPCR was carried out using SYBR Green qPCR Master Mix (Thermo Fisher Scientific) with gene-specific primer sets (Supplemental Table 2) on a StepOnePlus Real-Time PCR System (Thermo Fisher Scientific). Transcript levels of *HDAC6* and *SIRT2* were normalized to the expression of G protein subunit-like protein (*GBLP*; encoded by Cre06.g278222), and relative expression was calculated using the 2^-ΔΔCt^ method (Supplemental Table 3).

### Motility analysis

The swimming velocity of motile cells was determined by tracing their trajectories as previously described (Kubo et al., 2024). Cells were visualized under dark-field illumination with a 40× objective lens, and their movement was captured on a digital camera at a frame rate of 30 frames per second (fps). The recorded movies were subsequently analyzed using ImageJ.

### Ciliary regeneration assay

For ciliary regeneration analysis, deciliation was induced by acid shock by lowering the culture pH to 4.5 with 0.5 M acetic acid for 20 s before immediately returning it to pH 7.4 with 0.5 M KOH. Following the initiation of regrowth, cells were harvested every 15 min for up to 180 min and fixed in 0.3% glutaraldehyde. Ciliary lengths were quantified from micrographs using ImageJ by manually tracing a minimum of 50 cilia at each time point to obtain the average value.

### Statistical analysis

Data are presented as the mean ± standard deviation (s.d.), and error bars represent the s.d. Statistical comparisons between two groups were performed using an unpaired two-tailed Student’s t-test in Microsoft Excel, with P<0.05 considered statistically significant. Exact P-values and sample sizes (n) are shown in the corresponding figures, legends, or tables. RT-qPCR analyses were performed with three independent biological replicates (n=3).

### Use of AI tools

During the preparation of this manuscript, the authors used Gemini (Google) to improve the readability and language of the text. After using this tool, the authors carefully reviewed and edited the content as needed and take full responsibility for the content of the published article.

## Acknowledgements

Wild-type strain (cc124 and cc125) and *fla10-1* cultures used in this research were obtained from the *Chlamydomonas* Resource Center, supported by the US National Science Foundation.

## Funding

This work was supported by Takeda Science Foundation (to T.K.), Institute for Fermentation, Osaka (to T.K.), The Kato Memorial Bioscience Foundation (to T.K.), Research Grant from Human Frontier Science Program [RGP006/2023 (to T.O.) (https://doi.org/10.52044/HFSP.RGP0062023.pc.gr.168592)], Japan Society for the Promotion of Science [23K05829 and 26K09375 (to T.K.), 21H02654 (to T.O.) and 24H02285 (to T.O.), and 26K01948 (to T.O.)].

## Competing interests

No competing interests declared.

## Data and resource availability

All relevant data and details of resources can be found within the article and its supplementary information.

---

**Supplemental Table 1.**
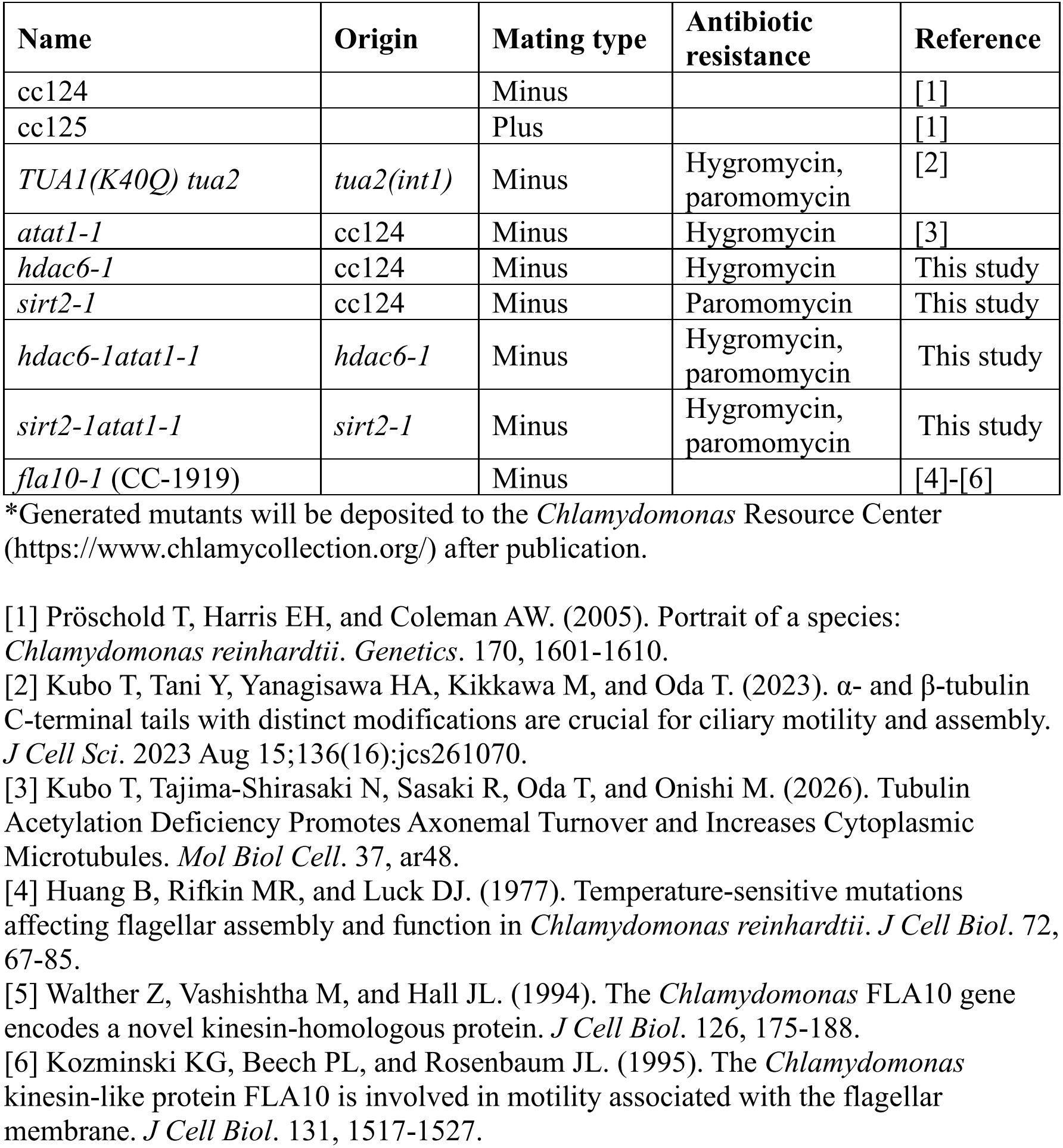
List of strains used in this study.

| **Name** | **Origin** | **Mating type** | **Antibiotic resistance** | **Reference** |
|---|---|---|---|---|
| cc124 |  | Minus |  | [1] |
| cc125 |  | Plus |  | [1] |
| *TUA1(K40Q) tua2* | *tua2(int1)* | Minus | Hygromycin, paromomycin | [2] |
| *atat1-1* | cc124 | Minus | Hygromycin | [3] |
| *hdac6-1* | cc124 | Minus | Hygromycin | This study |
| *sirt2-1* | cc124 | Minus | Paromomycin | This study |
| *hdac6-1atat1-1* | *hdac6-1* | Minus | Hygromycin, paromomycin | This study |
| *sirt2-1atat1-1* | *sirt2-1* | Minus | Hygromycin, paromomycin | This study |
| *fla10-1* (CC-1919) |  | Minus |  | [4]-[6] |

\*Generated mutants will be deposited to the *Chlamydomonas* Resource Center (https://www.chlamycollection.org/) after publication.
[1] Pröschold T, Harris EH, and Coleman AW. (2005). Portrait of a species: *Chlamydomonas reinhardtii*. *Genetics*. 170, 1601-1610.
[2] Kubo T, Tani Y, Yanagisawa HA, Kikkawa M, and Oda T. (2023). α- and β-tubulin C-terminal tails with distinct modifications are crucial for ciliary motility and assembly. *J Cell Sci*. 2023 Aug 15;136(16):jcs261070.
[3] Kubo T, Tajima-Shirasaki N, Sasaki R, Oda T, and Onishi M. (2026). Tubulin Acetylation Deficiency Promotes Axonemal Turnover and Increases Cytoplasmic Microtubules. *Mol Biol Cell*. 37, ar48.
[4] Huang B, Rifkin MR, and Luck DJ. (1977). Temperature-sensitive mutations affecting flagellar assembly and function in *Chlamydomonas reinhardtii*. *J Cell Biol*. 72, 67-85.
[5] Walther Z, Vashishtha M, and Hall JL. (1994). The *Chlamydomonas* FLA10 gene encodes a novel kinesin-homologous protein. *J Cell Biol*. 126, 175-188.
[6] Kozminski KG, Beech PL, and Rosenbaum JL. (1995). The *Chlamydomonas* kinesin-like protein FLA10 is involved in motility associated with the flagellar membrane. *J Cell Biol*. 131, 1517-1527.

**Supplemental Table 2.**
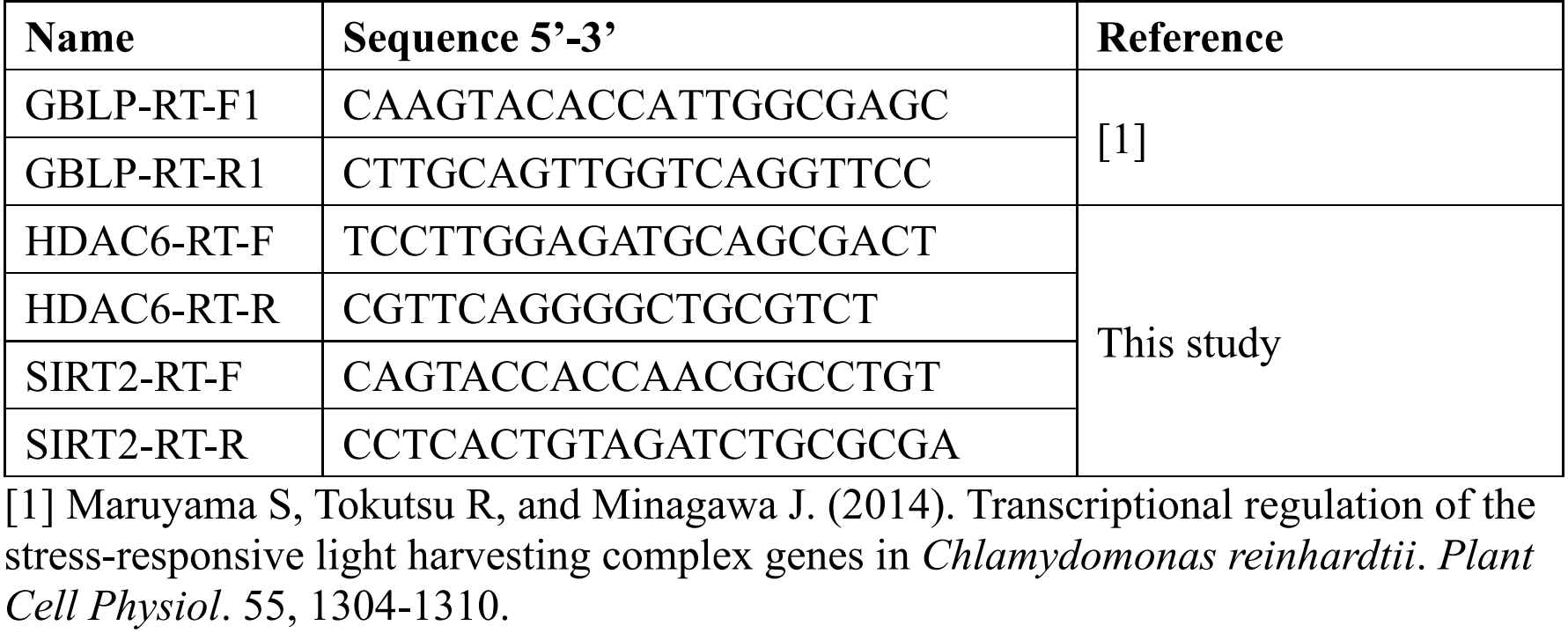
List of primers for RT-qPCR.

**Supplemental Table 3.**
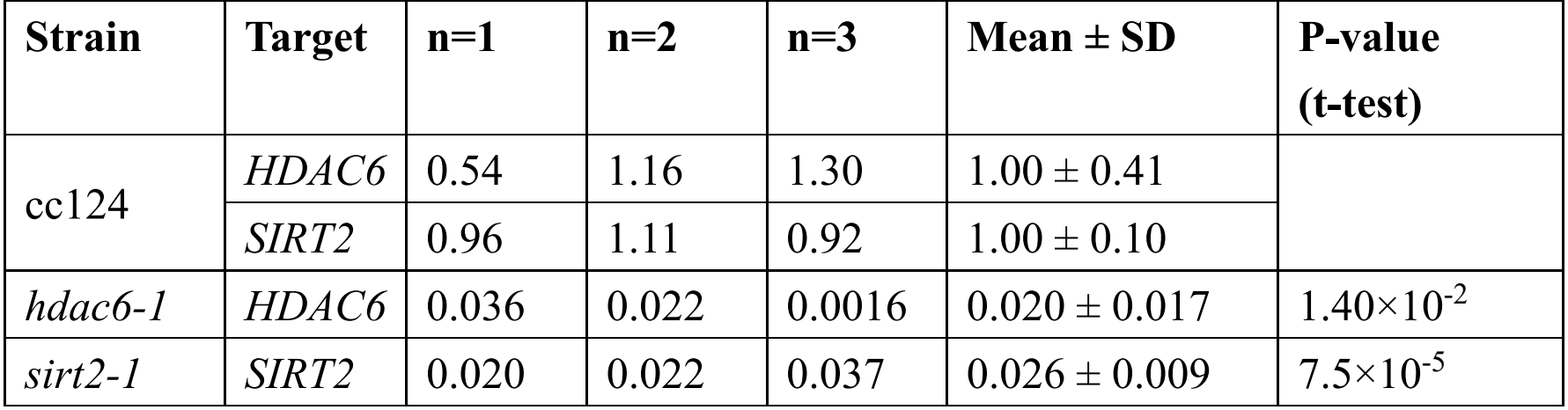
RT-qPCR analysis of *HDAC6* and *SIRT2* transcript levels.

**Supplemental Table 4.**
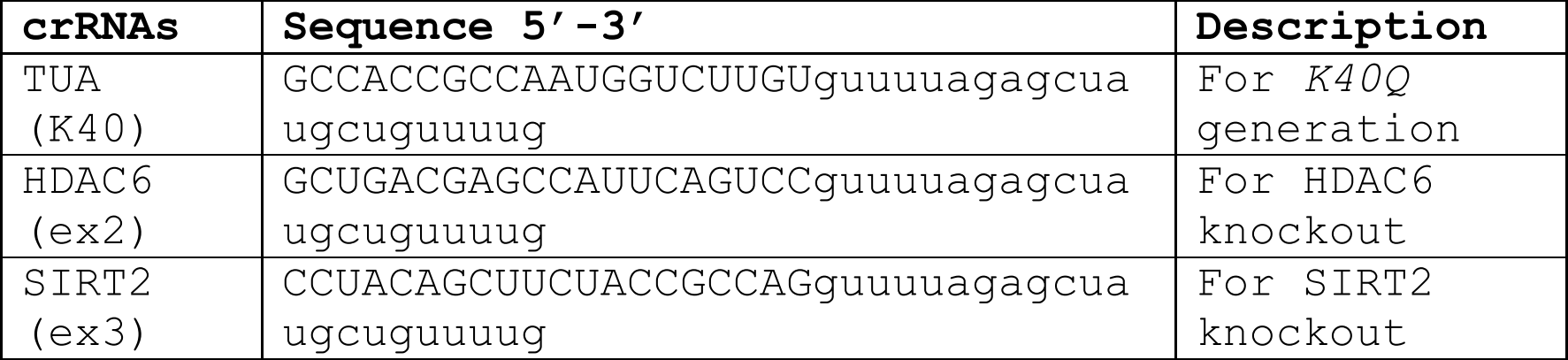
List of crRNA sequences.

**Supplemental Table 5.** Antibodies used in this study.

| **Antibody (clone)** | **Host** | **Dilution** | **Origin** |
|---|---|---|---|
| Anti-L-Lactyllysine (PTM-1401RM) | Rabbit | 1:1000 (WB)<br>1:100 (IFM) | PTM Biolabs |
| Anti-tyrosinated tubulin (TUB1A2) | Mouse | 1:200 (IFM) | Sigma-Aldrich |
| Anti-acetylated tubulin (6-11B-1) | Mouse | 1:5000 (WB)<br>1:200 (IFM) | Sigma-Aldrich |
| Anti-α-tubulin (B512) | Mouse | 1:5000 (WB)<br>1:200 (IFM) | Sigma-Aldrich |

## Notes

### Competing Interest Statement

The authors have declared no competing interest.

